# Annotation accuracy and differentiation order dissociate in fine-tuned single-cell foundation models

**DOI:** 10.64898/2026.12.07.772107

**Authors:** Kunhui Xu, Chenchen Wang, Fenfen Li, Xiaoyu Chen, Xinyu Wang, Yi Zhang, Tiancheng Pu, Jiahao Tang, Hongguang Cui, Peng Guo, Qi Dai

## Abstract

Clinical descriptions of tissue are ordinal, and single-cell studies of renewing epithelia now assign those stages by supervised fine-tuning of pretrained foundation models. Clinically, corneal grafts are judged by the stages the regenerated epithelium contains. Adapted models are selected by annotation accuracy, but whether adaptation preserves the order of the stages has not been measured on the same cells. Here we measured annotation accuracy and differentiation-order correlation on the same held-out cells in corneal epithelium, before and after fine-tuning, across Geneformer, scGPT-human and CellPLM, with donor-disjoint splits, three evaluation domains and repeated training. The two readouts separated in both directions. In Geneformer, macro-F1 rose from 0.442 to 0.649 while the differentiation-order correlation fell from 0.806 to -0.008. In CellPLM, a cross-entropy head and an ordinal head both reached a three-seed mean macro-F1 of 0.973, at differentiation-order correlations of -0.007 and 0.918. The loss was conditional, did not travel out of corpus, inverted into a gain in two epidermal controls, and depended on architecture and training budget. An ordinal objective with low-rank adaptation retained the gradient at a macro-F1 of 0.966 in the same-corpus test, although the ordinal head alone lost its advantage on a post-cutoff test. Accuracy therefore does not certify that an adapted representation preserves the order a differentiation analysis reads. The evaluation is released as a benchmark that tracks corpus exposure, so that both readouts can be reported on new datasets.

## 1 Introduction

Clinical decisions are frequently decisions about stage. A tumor is graded because grade sets the treatment, a wound is staged because the stage guides management, and a graft is judged by how much normal architecture it has rebuilt. In each case what guides management is position along a defined sequence, not the cell type alone: a tissue may contain the right cells in the wrong order. That order is read most directly where the sequence is physical, as in a renewing epithelium, where progenitor cells supply amplifying intermediates that produce the differentiated surface. The corneal epithelium is the instance used here: its four stages are resolved by single-cell atlases [1, 2], a cultured graft is assessed by the proportion of clonogenic cells it retains [3], and the stages, the atlas and a clinical readout are available together.

Annotation assigns those stages, increasingly by fine-tuning a pretrained single-cell foundation model rather than by clustering alone [4, 5, 6]. The adapted model is selected by held-out accuracy, a criterion well defined, easy to report and now standard, but about labels alone: it asks only whether the predicted class matches the annotated one. Downstream analyses read the same embedding for composition, marker programs and the order of cells along a trajectory. In a graft that order distinguishes an epithelium that regenerates from one that has healed without renewing, so an annotation selected by accuracy alone can be accurate and still clinically uninformative.

Those stages are ordered, and the pipeline treats them as if they were not: the property is discarded twice, in the loss and in the metric. Clinical grading handles order explicitly, and pathology and retinal systems are trained with ordinal or hybrid objectives [7], because collapsing an ordered scale discards the relation between categories [8]. Single-cell annotation carries the same order in its labels, but its objective is nominal cross-entropy and its metric accuracy, and neither distinguishes an ordered scale from an unordered one.

Benchmarks fine-tune a model and score its labels: they compare scGPT and Geneformer against baselines on annotation and integration [9, 10], extend to deployment [11], and evaluate perturbation tools [12, 13], but none reports the ordering of the adapted embedding. Work on ordering runs the other way and adapts nothing: UCE shows that a frozen model orders cells by lineage [14]; zero-shot benchmarks find the structure compressed or linearized [15, 16]; scTRAM benchmarks trajectory representations directly [17]; and layer-resolved analyses read signal from frozen intermediate layers [18, 19]. These studies all hold the model fixed, so none of them speaks to what fine-tuning does to the ordering. What neither provides is an ordering read from an adapted model.

The quantity in question is the correspondence between an embedding-derived ordering and a prespecified stage order, the differentiation gradient. We measure it as a differentiation-order correlation (Spearman *ρ*): each cell is projected onto the axis defined by the annotated stage centroids, and the resulting order is correlated with the stage ranks. Accuracy is invariant to label permutation, so testing for a change in *ρ* requires both quantities on the same cells.

We measured both on the same cells, comparing frozen and adapted Geneformer, scGPT-human and CellPLM [20] on the corneal epithelium under donor-disjoint splits, three evaluation domains and repeated training; because both readouts use the same held-out cells, a divergence reflects the adapted embedding, not the evaluation set. The two dissociate: accuracy improved while the ordering collapsed, and in one architecture a cross-entropy and an ordinal objective reached the same accuracy with opposite orderings. An objective that represents the ordering retained the gradient without accuracy loss; a nominal cross-entropy over the same labels did not. We release the evaluation as a benchmark that tracks corpus exposure.

## 2 Results

### 2.1 Fine-tuning improves annotation but collapses the same-corpus gradient

Fine-tuning improved annotation without preserving the order. On GSE153515, 14,775 held-out epithelial cells from two same-corpus donors showed donor-level macro-F1 rising from 0.442 to 0.649 while the differentiation-order correlation fell from 0.806 to -0.008; a paired donor-stratified bootstrap placed the shift at 0.815 (95% CI 0.737–0.898) with no replicate at or below zero (per-seed 0.752–0.849, same direction in both donors; Figure S3). LAA rose by only 0.010 (0.967 to 0.977) and sat 0.32–0.33 above its label-permutation null, so local adjacency does not track the loss (Table S16; Figure 2). Both donors improved in all three runs, but the naive arms missed the rare transient-amplifying cell (TAC) class (171 cells, 1.2%; Figure S9).

**Figure 1:**
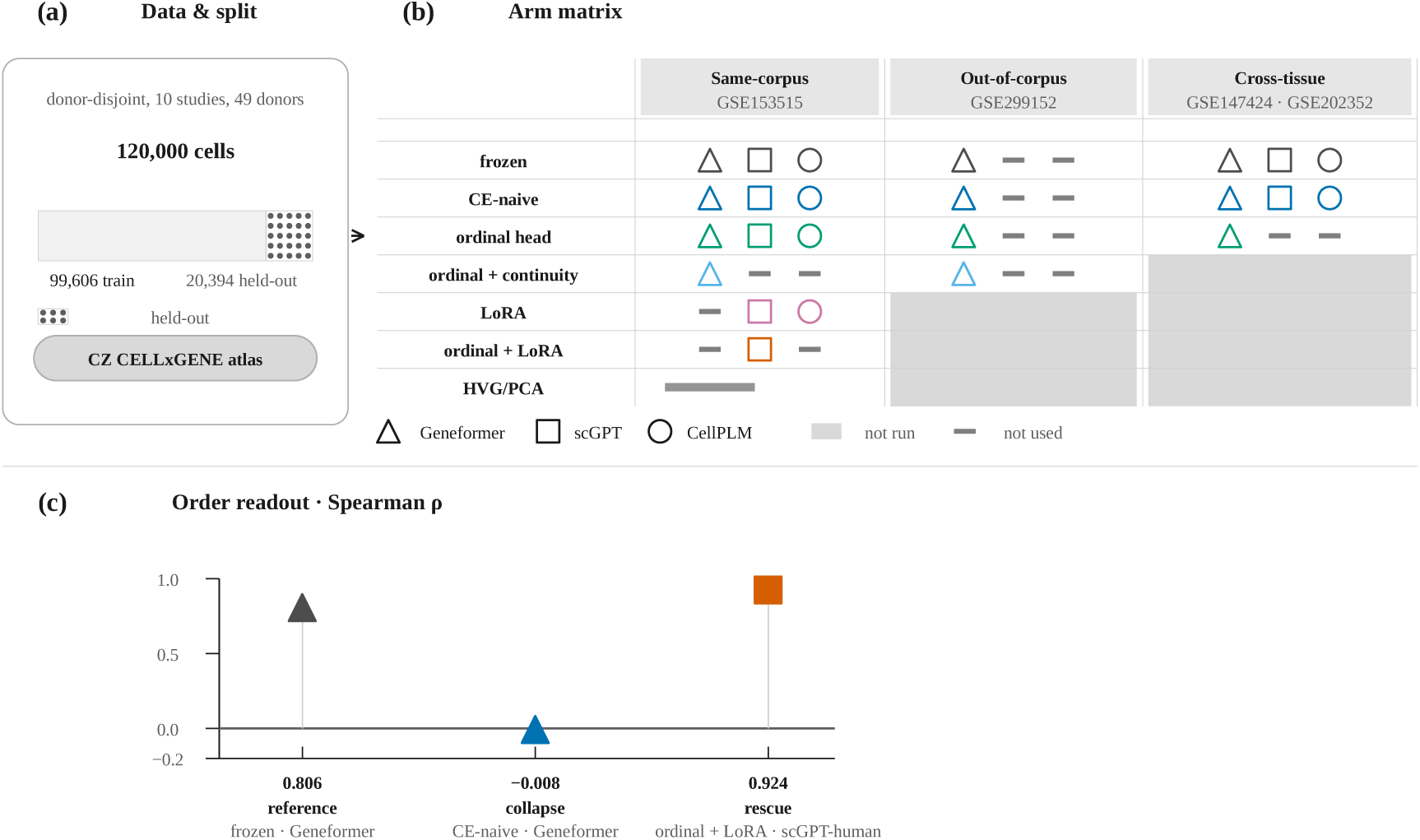
Study design and pre-specified evaluation contract. **(a) Data and split.** A donor-disjoint training atlas from CZ CELLxGENE (10 studies, 49 donors): 99,606 cells train and 20,394 are held out, with test donors never seen in training. **(b) Arm matrix.** Arms (reference: frozen, highly variable gene (HVG)/principal component analysis (PCA); fine-tuned: cross-entropy (CE)-naive, ordinal head, ordinal + continuity, low-rank adaptation (LoRA), ordinal + LoRA) × three evaluation domains × three families (shape: △ Geneformer, □ scGPT-human, ◦ CellPLM). A light-gray region marks an arm not run in that domain and a gray dash an architecture not used for it. **(c) Order readout.** Differentiation-order *ρ* for representative arms (0.806 frozen · Geneformer, −0.008 CE-naive · Geneformer, 0.924 ordinal + LoRA · scGPT-human), showing the collapse and its cross-backbone rescue (dashed segment marks the backbone switch). **Statistics.** *ρ* is the differentiation-order correlation: the Spearman correlation between the embedding-derived ordering and the specified stage ranks; single-run arms carry no interval. **Provenance.** Accessions GSE153515, GSE299152, GSE147424, GSE202352; per-arm checkpoints in Figure 6.

**Figure 2:**
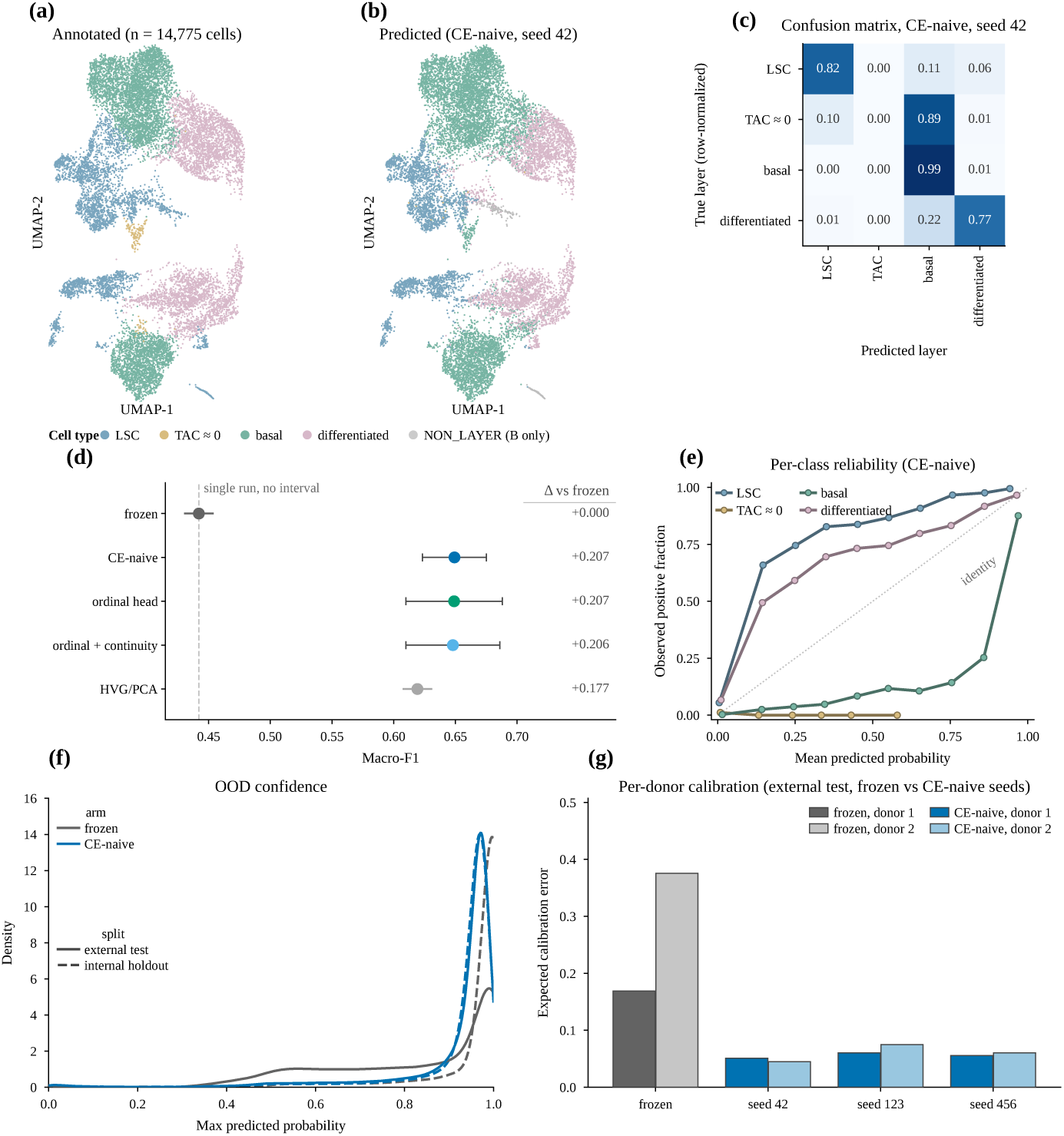
Fine-tuning improves annotation on the same-corpus holdout. **(a) Annotated UMAP.** The 14,775 epithelial cells of the external holdout (GSE153515), colored by harmonized cell type on the Harmony embedding. **(b) Predicted UMAP.** CE-naive (Geneformer, seed 42) predicted labels on the same embedding, with the rejection class in reference gray. **(c) Confusion matrix.** CE-naive, row-normalized: correctly graded labels dominate, with basal→differentiated the main confusion. The row labeled “TAC ≈ 0” is the rare transient-amplifying class (n = 171): the model never predicts it, 89% (152/171) of its cells are assigned to basal, and its F1 is zero. **(d) Macro-F1 forest (+**Δ). Donor-level macro-F1 per arm against the frozen rule (Δ = 0), with each arm’s Δ in the right gutter. **(e) Per-class reliability.** One-vs-rest reliability of the CE-naive arm over 10 equal-width half-open bins, with the identity line. **(f) Out-of-distribution confidence.** Density of the per-cell maximum predicted probability (external versus internal, pooled over CE-naive seeds). **(g) Per-donor calibration.** Expected calibration error per external-test donor for the frozen run and the three CE-naive seeds. **Statistics.** Panel d: adapted arms are three-seed means with donor-bootstrap 95% CI, reference arms single runs without intervals; panels e and f share the fixed binning and draw no interval. TAC is the one exception to the accuracy gain (F1 = 0.00 for CE-naive, ≤ 0.018 in all arms; n = 171). **Provenance.** GSE153515, 14,775 cells from two donors (5,339 and 9,436); per-class supports 3,423 LSC, 171 TAC, 6,698 basal, 4,483 differentiated; panels (e)–(g) are as in Figures S1 and S2.

The HVG/PCA reference retained 0.821 at macro-F1 0.619 (Table S16), so the accuracy gain came on a baseline that already ordered the cells well. The loss was largest in upper layers: L1–L4 correlations ran from about 0.41 to 0.84, at L12 the frozen model peaked where the adapted checkpoints ended near zero, and the early-layer signal stayed accessible (Figure 3).

**Figure 3:**
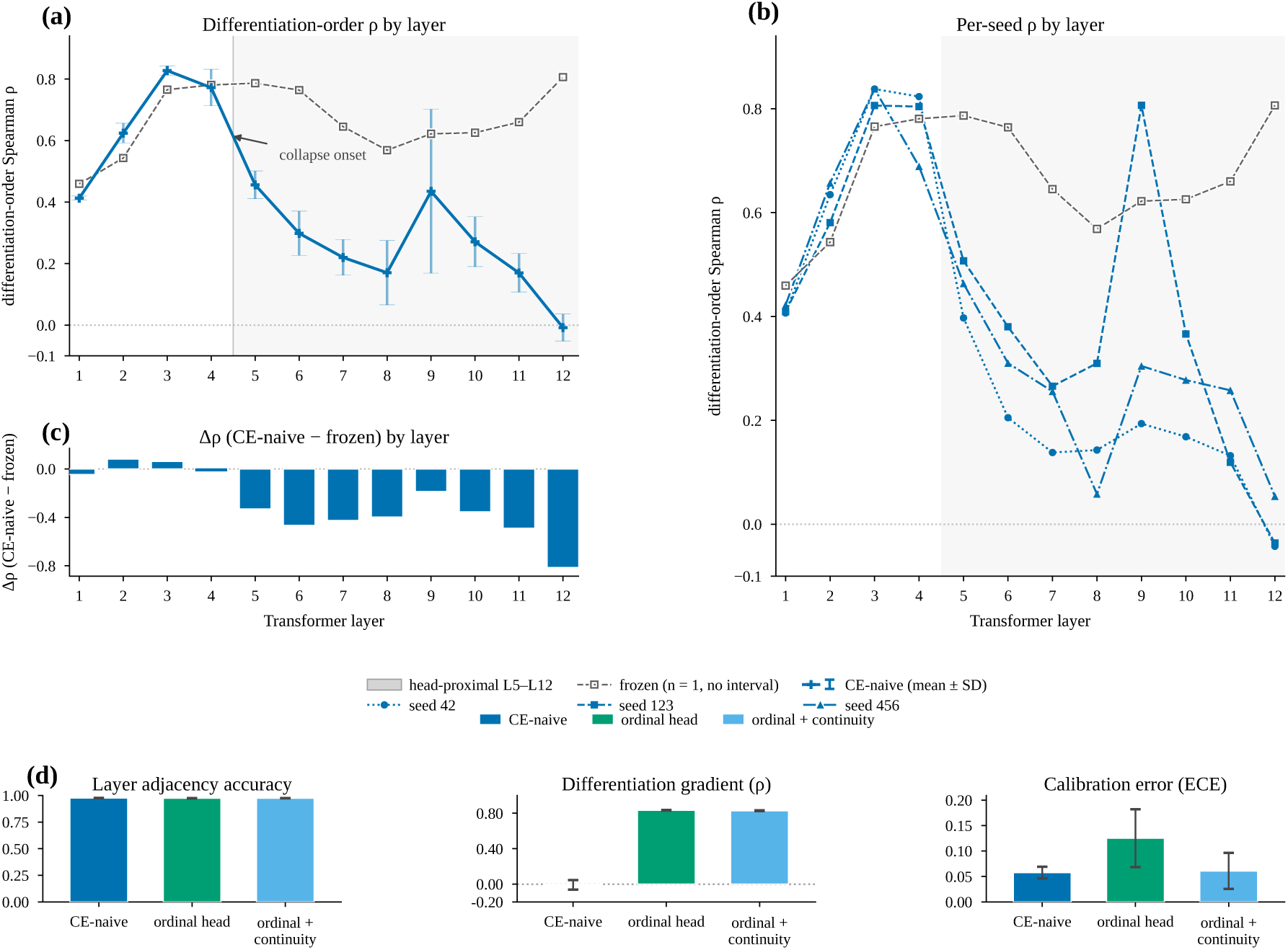
The ordering collapse is head-proximal. **(a) Layerwise** *ρ*. Differentiation-order correlation *ρ* across Geneformer hidden layers L1–L12 for the frozen reference and the CE-naive arm: the frozen model retains the ordering throughout, whereas after fine-tuning it is preserved in early layers and decays across the shaded head-proximal region (L5–L12), leaving the final representation collapsed (*ρ* = 0, dotted). **(b) Per-seed layerwise** *ρ*. Three CE-naive seed trajectories against the same frozen reference. **(c)** Δ*ρ* **by layer.** CE-naive minus frozen per layer, with Δ*ρ* = 0 dotted. **(d) Continuity metrics.** Per-arm LAA, differentiation-order *ρ* and ECE as three bars against the *ρ* = 0 rule. **Statistics.** CE-naive is the mean of seeds 42/123/456 with capped ±1 SD (frozen single run); panel d bars use ±1 sample SD, and the CE-naive ECE uses the corrected half-open binning. **Provenance.** GSE153515 holdout (n = 14,775); CE-naive epoch-3 checkpoint (step 7473); panel (b) is as in Figure S7.

### 2.2 Adaptation flattens the stemness gradient and weakens the corneal differentiation signal

The same cells showed the tissue programs flattening with the ordering. Along the frozen axis, stemness declined (Spearman -0.407; 95% CI -0.421 to -0.394) and the KRT12/KRT3 program rose (+0.69); across three naive runs both flattened (stemness +0.02 ± 0.03, differentiation +0.29 ± 0.03; population SD; Figure 4b). Gene-level shifts were similar (KRT15 -0.53 to -0.06, KRT19 -0.41 to -0.12), NFIB and CDH3 entered the stemness score without annotation (-0.16, -0.07), and TP63 was basal-peaked here (+0.13). Cycling separated the proliferative TAC compartment (mean 3.15 against <0.05 elsewhere; Figure 4d), with PCNA and MCM2 peaking there, a fixed expression difference rather than an axis-dependent gradient.

**Figure 4:**
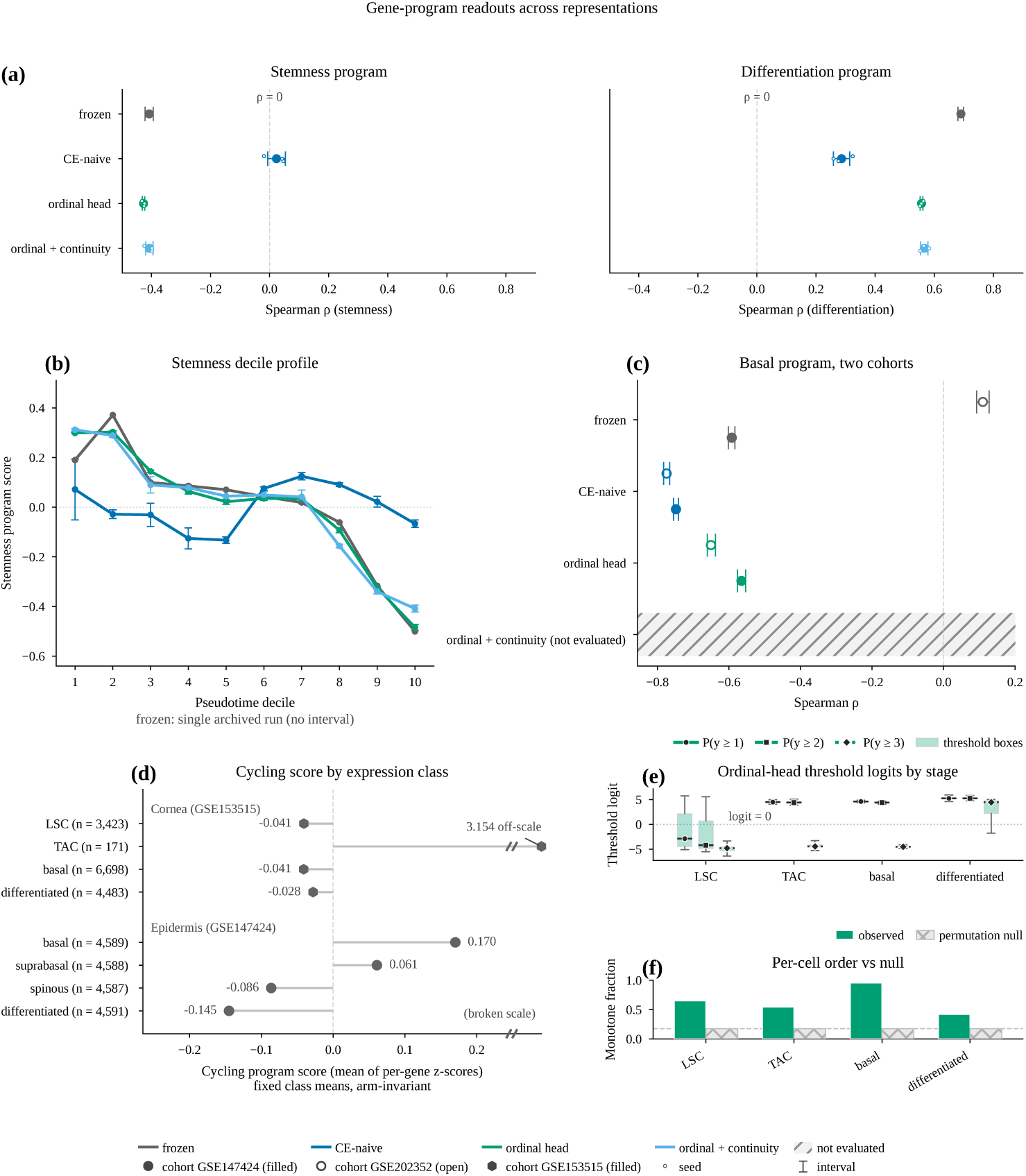
Program-level readouts track the collapse and its rescue. **(a) Gene-program scores vs pseudotime.** Spearman *ρ* between two fixed program scores and each arm’s pseudotime axis, by program; filled dot = arm estimate, open circle = individual seed. **(b) Stemness along pseudotime.** Decile mean score per arm (mean ± SD); frozen and the ordinal head stay above CE-naive. **(c) Basal program in epidermis.** Cohort-level basal-program *ρ* per arm for two cohorts (filled = GSE147424, open = GSE202352). **(d) Cycling program by expression class.** Fixed class means (arm-invariant, not a model readout), with the off-scale TAC mean on a broken axis; cohorts are cornea GSE153515 (hexagon), GSE147424 (filled circle) and GSE202352 (open circle). **(e) Ordinal-head threshold logits by stage** (n = 14,775; ordinal head, seed 42, checkpoint-7473; as in Figure S10). **(f) Per-cell order vs null** (same n = 14,775; ordinal head, seed 42, checkpoint-7473). Monotone-ordering fraction against the permutation null. **Statistics.** Panel a: frozen 95% cell-bootstrap CI (single archived run), adapted arms ±1 SD over seeds 42/123/456; panel c intervals are cell-bootstrap. **Provenance.** Cornea GSE153515 (n = 14,775); epidermis GSE147424 (n = 18,355) and GSE202352 (n = 14,461); panels (e) and (f) are as in Figure S10.

### 2.3 The gradient loss does not travel out of corpus and inverts into a gain in epidermis

The loss tracked the training rather than the corpus. Against the same-corpus holdout we compared GSE299152, a post-cutoff out-of-corpus dataset [21] (21,374 epithelial cells, three donors), and human epidermis as a cross-tissue control. GSE299152 retained a positive association (0.707 frozen vs 0.641 ± 0.030 after naive fine-tuning), unlike the near-zero same-corpus endpoints (Table S17; Figure 5). In both epidermal cohorts the loss inverted into a gain (GSE147424 0.239 to 0.455; GSE202352 0.518 to 0.714, seed 42), and both were in-corpus, so corpus membership does not fix the direction.

**Figure 5:**
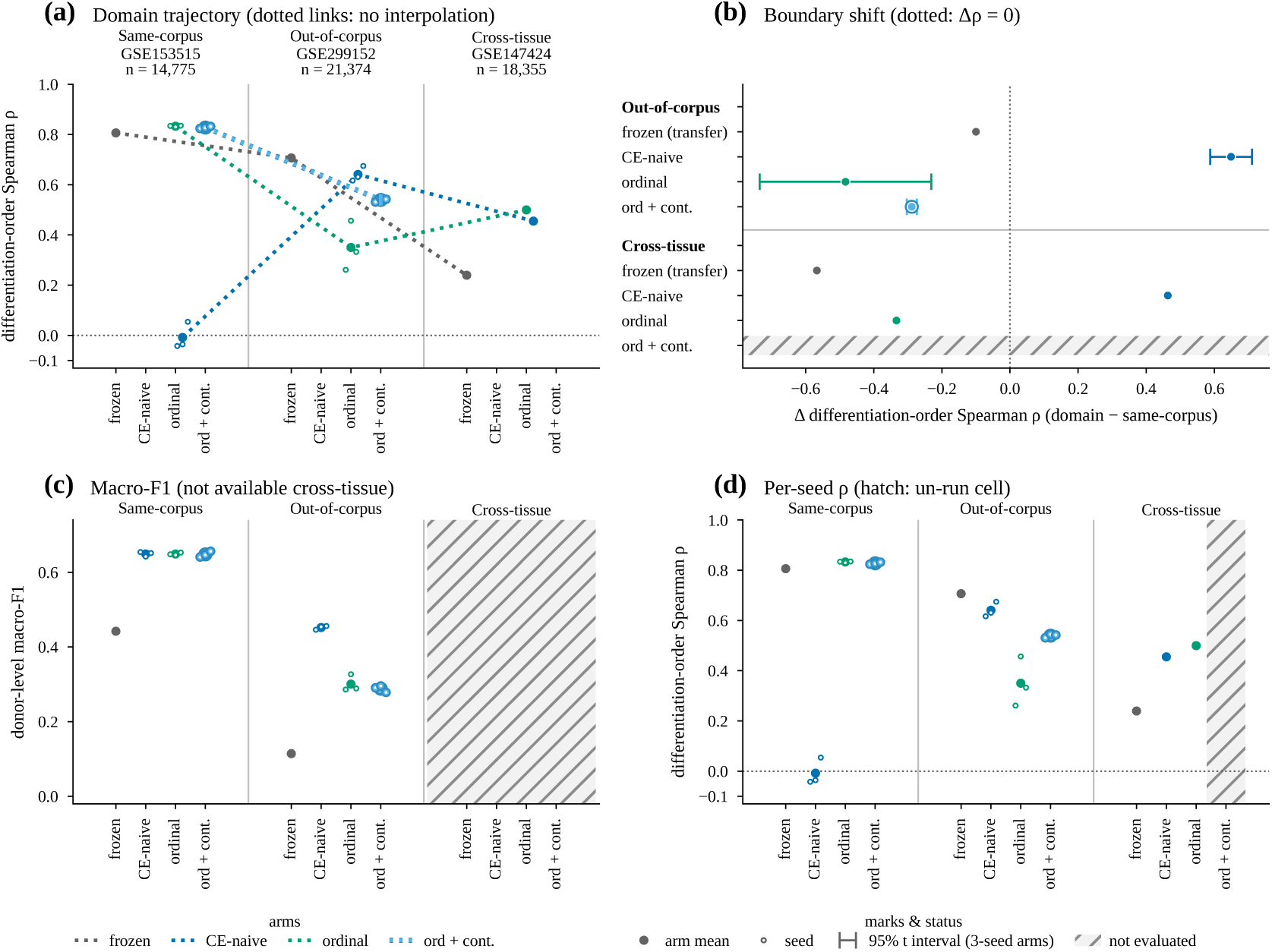
The collapse depends on the evaluation domain. **(a) Domain trajectory.** Differentiation-order *ρ* per arm across the three domains (same-corpus → out-of-corpus → cross-tissue), one line per arm and one dot per run, with individual seeds for adapted same-corpus arms. **(b) Boundary shift.** Per-arm Δ*ρ* forest from same-corpus to out-of-corpus and to cross-tissue, against the dotted Δ*ρ* = 0 rule. **(c) Macro-F1 across domains.** Donor-level macro-F1 on the same domain axis; the cross-tissue band carries no classifier score and takes the not-evaluated gray. **(d) Per-seed** *ρ* **across domains.** Every seed as one dot, with the hatch marking an un-run cell. **Statistics.** Same-corpus and out-of-corpus adapted arms are three-seed means (b: ±95% t interval); frozen and cross-tissue arms are single runs; ordinal + continuity was not evaluated cross-tissue; dotted rules are null references. Checkpoints: final epoch-3 (step 7473). **Provenance.** All arms Geneformer; GSE153515 (n = 14,775), GSE299152 (n = 21,374), GSE147424 and GSE202352 epidermis.

The epidermal programs moved with it: the basal-keratin program declined (-0.59 frozen, -0.75 naive) with a naive cycling correlation of -0.23, consistent with the basal-to-suprabasal transition [22], and adapted axes recovered negative basal-program associations on GSE202352 (-0.65 to -0.79; Figure 4c). Under the one-epoch budget the six seeds gave -0.133 to 0.201 (mean 0.058; Table S8), so the loss was present at the shorter budget. Two further scGPT corneal datasets, both out-of-corpus, showed the opposite: adaptation strengthened the correlation (GSE186433 0.418 to 0.816/0.819; GSE155683 0.528 to 0.836/0.877), so the loss did not transfer, and neither corpus inclusion nor initial axis strength predicted the outcome.

### 2.4 The verdict does not depend on the axis definition

The readout does not depend on how the axis is built. Diffusion pseudotime (DPT), rooted in the limbal stem cell (LSC) class, ordered the same cells at 0.850 for frozen embeddings (95% CI 0.842–0.858) but only 0.323–0.348 for naive checkpoints (Figure S11); the frozen centroids ordered perfectly on their own projection (1.0 vs 0.4) and the frozen axis was not the dominant variance direction (cosine 0.412). Axis, marker and rank variants changed how large the CellPLM loss appeared, but the ordinal arm retained the gradient throughout and reversing the ranks only flipped its sign (verdicts in SM5). A fixed-direction control agreed: 0.789 frozen self-projection, 0.921 for ordinal + LoRA against 0.924 with checkpoint-specific axes, and 0.656 for the naive checkpoints.

### 2.5 Loss depth and seed sensitivity differ across architectures

Where the loss appeared, and how reliably, differed by architecture. A separate same-corpus arm from the van Zyl atlas [23], represented in scGPT-human’s census [6], held 62,640 epithelial cells after a ciliary-muscle exclusion pre-specified in an internal protocol, with Hu0216 (20,158 cells) held out; its three-stage axis had a frozen correlation of 0.789.

scGPT-human was strongly checkpoint- and seed-dependent: validation-selected checkpoints spanned 0.337–0.577 (mean 0.440 at macro-F1 0.931, Table S7), the five seed-final correlations ran from -0.091 to 0.833, and re-initializing the head alone moved the endpoint into 0.572–0.804. CellPLM lost the gradient at the entry layer (0.906 at the embedder output to 0.118 at L1, with frozen L1 at 0.771), and its single-seed LoRA run reached 0.873 at macro-F1 0.958; two further protocols stayed positive (epidermal 0.094 to 0.835; leave-one-donor Hu0220 0.814 to 0.659).

### 2.6 In CellPLM the mean gradient loss emerges after accuracy plateaus

In CellPLM accuracy plateaued long before the ordering did: naive cross-entropy retained 0.879 at three epochs and 0.862 at fifteen (macro-F1 0.959), was down to 0.779 at thirty (0.971) and 0.122 at sixty (seeds +0.457 to -0.062), and the convergence runs ended at -0.007 after macro-F1 had risen from 0.835 to 0.973 and stopped changing at thirty epochs (Figure 6c). Ordinal supervision with low-rank adaptation held 0.922 at macro-F1 0.950, and ordinal supervision alone 0.918, so the adapters contributed little here (Table S11).

**Figure 6:**
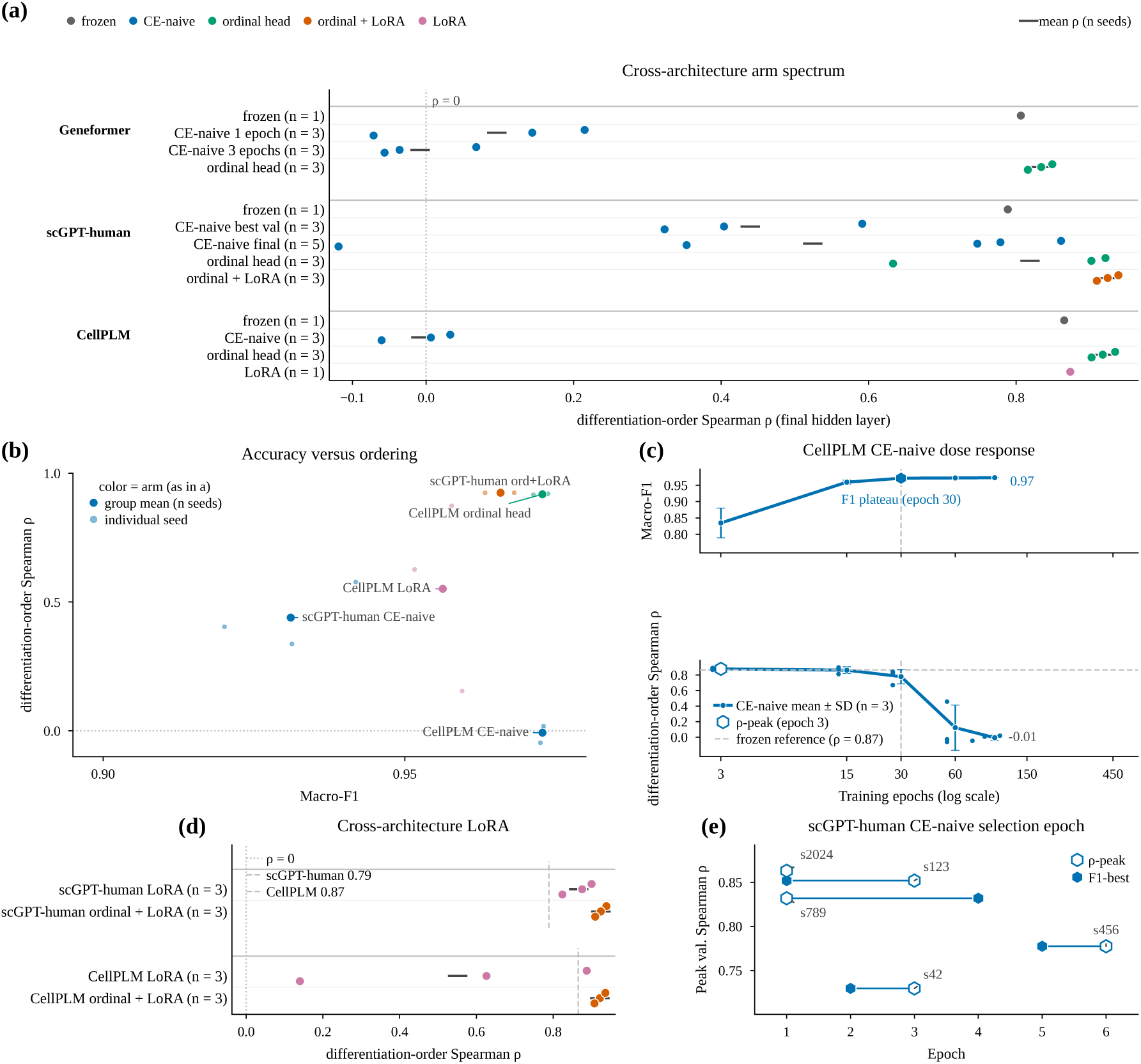
Cross-architecture spectrum of the ordering collapse. **(a) Per-arm spectrum (final hidden layer).** Rows group by family (Geneformer, scGPT-human, CellPLM); point shape keys the architecture, color the arm, and each row prints its run mean. **(b) Accuracy vs ordering.** Macro-F1 against differentiation-order *ρ* for the fine-tuned arms on one shared three-class base (van Zyl same-corpus test donor Hu0216; LSC, basal and differentiated classes): arms at near-identical macro-F1 span the whole *ρ* range. **(c) CellPLM dose response.** Macro-F1 and *ρ* against training length (log epochs) with the frozen reference; accuracy saturates before the ordering collapses. **(d) Cross-architecture LoRA.** LoRA and ordinal + LoRA arms in the two families that could be run (scGPT-human, CellPLM), each against its own frozen reference; the Geneformer LoRA arm is not evaluable (out of memory, OOM). **(e) Selection epoch.** For scGPT-human CE-naive, the validation-*ρ*-peak epoch against the macro-F1 selection epoch, one span per seed (n = 5). **Statistics.** Panel a: frozen n = 1, adapted arms n = 3 except scGPT CE-naive final n = 5 and CellPLM LoRA n = 1 (c: ±1 SD over 3 seeds); panel d rows are three-seed summaries. **Provenance.** Frozen reference *ρ* = 0.81 (Geneformer) / 0.79 (scGPT-human) / 0.87 (CellPLM); seeds 42/123/456 (plus 789/2024 in the scGPT final row).

### 2.7 Classical baselines recover the axis

The frozen foundation-model representation was not the strongest available axis description. Six classical baselines (harmony, four HVG/PCA variants and scVI) reached 0.840–0.865, above the frozen scGPT-human reference (0.789), and the ordinal + LoRA margin over the best was 0.059 (Table S10).

### 2.8 Ordinal supervision and LoRA preserve stage ordering in same-corpus tests

An ordinal head retained the Geneformer gradient on the same-corpus holdout: 0.833 (range 0.830–0.835) at macro-F1 0.649, close to naive accuracy with a far stronger gradient. Cross-entropy on the same four labels retained only 0.254 over 7,473 steps and 0.158 for the epithelial subset (2,616 steps), 0.579 below the ordinal head (95% CI 0.541–0.631); ordinal + continuity gave 0.828 at 0.648 (Table S16). The ordinal axes also kept the program associations (stemness -0.427 against -0.407 frozen; differentiation +0.557 against +0.690 and +0.286 naive).

On scGPT, the short three-epoch protocol favoured the ordinal head (0.819 vs 0.555; macro-F1 0.959 vs 0.922; Table S12), and at 15 epochs with validation selection ordinal + LoRA was best (0.924 at 0.966) against cross-entropy 0.440 at 0.931 and LoRA-only 0.867 at 0.934, with final checkpoints agreeing. In CellPLM the ordinal arm reached 0.918 against -0.007 for cross-entropy at the same macro-F1 (0.973), an accuracy-matched pair opposite on order, so the difference cannot be attributed to classification. On the post-cutoff test the ordinal head gave 0.350 and ordinal + continuity 0.539, both below cross-entropy’s 0.641, at macro-F1 0.29–0.30 against 0.452; ordinal + LoRA was evaluated only on the same-corpus scGPT test.

### 2.9 Statistical controls

In the 26-test primary family the frozen and ordinal correlations had adjusted *q* ≈ 0.009 and the naive test *q* = 1.0; these test positive association, and arm contrasts come from the paired bootstrap. A separate 21-test cross-model family had 20 associations at *q <* 0.05, with the later CellPLM and scGPT ordinal + LoRA tests outside it. The ordinal arms retained the gradient and the cross-entropy arms did not.

## 3 Discussion

The two readouts did not move together. In Geneformer, donor-level macro-F1 rose from 0.442 to 0.649 while the differentiation-order correlation fell from 0.806 to -0.008; in CellPLM a cross-entropy head and an ordinal head both reached 0.973 at correlations of -0.007 and 0.918. Two arms that annotation cannot tell apart differ almost completely in the geometry a differentiation analysis reads.

Accuracy is invariant to any permutation of the labels, so renaming the four stages leaves macro-F1 unchanged and class-wise reporting does not recover the order; the objective carries the same assumption. Readouts of ordering exist, though not for adapted models: EmmaEmb separates neighborhood alignment from classifier-recoverable information [24], scTRAM assesses local and global misordering [17], and NESS perturbs a low-dimensional embedding [25]. What the fine-tuning does also depends on the setting: the dissociation was severe on the same-corpus holdout, smaller post-cutoff, and inverted into a gain in two epidermal controls, with Geneformer losing its gradient under both budgets, scGPT-human checkpoints ranging from collapse to retention across five seeds, CellPLM losing it only after accuracy had saturated (one seed retained 0.457), and head initialization moving the endpoint. Where it arises also differs: head-proximal in Geneformer, entry-layer in CellPLM.

The collapse was avoidable without an accuracy trade-off: in Geneformer an ordinal head held 0.833 at a macro-F1 close to cross-entropy, and on the scGPT-human same-corpus test the ordinal head with low-rank adaptation reached 0.924 at 0.966. The head changes what the loss represents and the adapters limit how far the backbone moves. Hierarchical cross-entropy [26] and EMP-FM [27] alter the target without measuring whether the ordering survives, and the ordinal head alone lost its advantage post-cutoff, so the combined recipe is a demonstrated option, not a prescription. The biological readouts agreed: ordinal arms kept the stemness and differentiation associations that naive adaptation flattened.

The pattern is not specific to single-cell models. Wherever a supervised objective collapses a continuum into classes, the metric that scores the classes is blind to it; tumor, retinal and developmental staging are ordinal constructs [8, 7], yet their models are still compared by accuracy [28]. Published trajectory studies use embeddings from supervised fine-tuning [27] and report the resulting order as a property of the data, so some published orderings may describe the adapted representation rather than the tissue. The limits are those of the data: exposure is incompletely observable, coverage is uneven (two donors in the primary holdout, three post-cutoff, one for scGPT-human), stage references summarize order without reconstructing a branching trajectory, and the centroid-fitted axis shares markers with annotation; out-of-corpus validation of the combined recipe remains to be done. An adapted embedding can be graded accurately and still place cells in the wrong order, so the same model should be read twice, with both readouts on the same held-out cells, for any tissue whose analysis reads a progression.

None of these limits changes the measurement itself: both readouts were computed on the same cells, and under that design the dissociation is observable, conditional, and in the same-corpus setting avoidable. Both readouts, the locked split and the corpus-exposure record are released, so that the same comparison can be made on new datasets.

## 4 Materials and Methods

### 4.1 Datasets and splits

#### Training atlas

Training and internal-test data came from the Single cell atlas of the human ocular surface (CELLxGENE collection 0f7d022a-46c7-4e64-be4c-e34adbb78089, dataset 8ef06ea4-8d0f-4303-a652-7d4604402b1f; file identifier, MD5 and schema version in Supplementary Methods). The pre-publication consortium resource had no journal publication or DOI and was cited as a collection [29]; it aggregated ten studies of corneal, limbal, scleral and fetal ocular-surface tissue [2, 30, 31, 1, 32, 33, 34]. The AnnData object held 120,000 cells with 20 curated and 31 author-assigned labels.

#### Labels

Author labels were mapped to five layers: limbal stem cells (LSC, including LPC and fetal epithelial progenitors; 0), transient-amplifying cells (TAC; 1), basal cells (Epi-PMC; 2), wing cells (Epi-TDC/PMC; 3) and squamous cells (Epi-TDC/unknown epithelium; 4). Here Epi denotes epithelium, LPC limbal progenitor cells, PMC post-mitotic cells and TDC terminally differentiated cells, and a slash marks labels merged into one layer. Non-epithelial populations received index −1 (NON_LAYER) and were excluded; wing and squamous were merged into a differentiated class for the external four-class task.

#### External tests

GSE153515 [2, 30] contained 17,587 cells from two donors (GSM4646295, GSM4646296) and 32,738 input features; GSE299152 [21] contained 26,628 human cells from three donors and 36,601 features. They provided the same-corpus and post-cutoff out-of-corpus tests for Geneformer; corpus status is distinguished from separation from the atlas in Section 4.7.

#### Splits

The atlas was split by donor before fitting: 49 donors (99,606 cells) to training and 25 (20,394 cells) to internal testing, with no overlap. A stratified 80/20 split gave 79,684 fitting and 19,922 validation cells, and every arm batches the fitting cells (7,473 optimizer steps at batch 32 for three epochs). Both partitions represented all 20 curated and 31 author labels, a locked manifest recorded donors, counts, label distributions and SHA-256 checksums, and no cells were reassigned. Donor grouping addresses dependence among cells from one individual that a cell-level split would not remove [35].

### 4.2 External test annotation

GSE153515 lacked observation-level annotation, so labels were built before evaluation from locked parameters (Supplementary Methods). Eight curated marker sets covered the epithelial and non-epithelial identities, scored on the full 32,738-feature matrix (Figure S8). Quality control retained 15,827 of 17,587 cells (90.0%) and 10,605 genes (Figure S4); highly variable gene selection, log-normalization, scaling and PCA preceded Harmony correction [36] and Leiden clustering (Figure S12), and cluster genes were called by Wilcoxon rank-sum. Enrichment among the top 200 genes was *E* = (*n*_in_*/n*_total_)(1 − mean rank*/*200), and clusters below 0.3 were assigned NON_LAYER, leaving 14,775 epithelial cells (3,423 LSC, 171 TAC, 6,698 basal, 4,483 differentiated). GSE299152 used the same pipeline with two recorded deviations: 23,970 of 26,628 cells (90.0%) and 11,274 genes were retained, giving 15,921 LSC, 1,099 basal and 4,354 differentiated cells (21,374 epithelial), with no TAC class because proliferation markers appeared in fewer than 0.6% of cells.

### 4.3 Models and adaptation

The Geneformer comparison used seven configurations of the same training and test split (Table S15): two non-adapted references, HVG/PCA with a linear classifier and a frozen Geneformer with a linear probe, and five adapted arms. Arms 3 to 5 fixed the label set and varied supervision (cross-entropy over the author labels; an ordinal head over the epithelial stages; the ordinal head with the continuity term); Arms 6 and 7 fixed supervision at cross-entropy over the four stage labels and varied the budget (2,616 against 7,473 optimizer steps).

Ordinal supervision encoded stage order through unconditional cumulative targets. For *K* = 4 stages, three logits *f_ik_* per cell were trained against *t_ik_* = **1**(*y_i_* ≥ *k*) with a mean BCEWithLogits loss over valid cells and thresholds, so every epithelial cell contributed to every threshold, without conditional training subsets or a cumulative-product transformation. This unconditional cumulative-threshold ordinal head differs from conditional CORN [37]; the scGPT-human and CellPLM implementations likewise used threshold BCE with mean reduction and sigmoid threshold-count decoding.

Logits came from the classifier on the dropout-transformed pooled BERT output, and geometry was read from the position-0 final hidden state. Inference used *p_k_* = *σ*(*f_k_*) and *ŷ* = Σ*_k_* **1**(*p_k_* ≥ 0.5) with unconstrained outputs, and monotonicity was checked afterward against a within-cell permutation null (Figure S10). For probability-based evaluation, adjacent differences were clipped at zero and rows renormalized, with macro-F1 from threshold counts and ECE from the argmax and maximum probability of the repaired distribution; the two decoding rules need not agree. Training centroids were recomputed each epoch by a callback, the continuity term used the five-layer map and the ordinal loss the four-stage harmonization.

### 4.4 Frozen probes across model families

#### scGPT-human

Frozen representations used perturblab/scgpt-human (version and commit in Supplementary Methods), with log1p inputs tokenized CLS-first and the final CLS vector as the embedding. The stage-rank readout was the same geometric definition, and these were within-dataset self-probes of separability, not donor-disjoint transfer.

#### scFoundation

The 01B-resolution checkpoint is an xTrimoGene encoder–decoder with 119.25M parameters [38] whose concatenated embedding pools last-layer, second-to-last-layer, max-pooled and mean-pooled representations. Its corpus exceeded 50 million human cells but was not enumerated, so membership of either external source was unknown, not demonstrated to be out-of-corpus.

#### UCE

Official inference [14] used human species and expression-weighted gene sampling, with a CLS embedding and L2 normalization. Each dataset was embedded with seeds 42, 123 and 456 because sampling is stochastic, and results were averaged over these repeats (Table S4), which were not independent fine-tunings. GSE153515 was absent from the closest queryable census release (2023-05-15) and GSE299152 postdated the corpus, so the out-of-corpus designation for UCE was inferential.

### 4.5 Fine-tuning protocols across model families

The main Geneformer comparison used three epochs; controls followed the one-epoch convention [4] and the 15-epoch, best-validation scGPT convention [6] under an amendment pre-specified in an internal protocol.

For the van Zyl arm [23], a pre-specified exclusion removed 13,584 ciliary-muscle cells, leaving 62,640 epithelial cells on a three-tier axis (LSC, basal, differentiated) because the locked gene filter removed the cycling markers needed for TAC. Hu0216 (20,158 cells) was locked as the test donor and four others supplied 42,482 cells. Gates G1 and G0 and the frozen-probe caveats are specified in Supplementary Methods.

Naive scGPT cross-entropy used 31 author-assigned labels under shared hyperparameters; the three-epoch ordinal head used all 42,482 training cells and a final checkpoint. The 15-epoch protocol reserved 4,247 cells (10%) for stratified donor-by-layer validation, leaving 38,235 for fitting, with the manifest locked before training and Hu0216 excluded; the longer-budget arms shared this split and selected checkpoints by validation macro-F1. Test intervals used cell resampling because only one test donor was available. Seeds 42, 123 and 456 defined the recipe summaries, and the final-epoch sensitivity added 789 and 2024. Ordinal + LoRA combined the unconditional head with a LoRA adapter (configuration in Supplementary Methods) for 15 epochs.

CellPLM v1.0.0, an 85M-parameter Flowformer encoder [20], used seeds 42, 123 and 456 with 38,233 fitting and 4,249 validation cells and the official CellTypeAnnotationPipeline (three-class cross-entropy head or two ordinal thresholds). Checkpoints were selected by validation F1; training ran 78/123/129 epochs for the ordinal arm and 83/118/97 for cross-entropy under a 2,000-epoch cap. Test evaluation used 1,000 cell-bootstrap and 100 label-shuffle replicates, three-seed summaries used sample SD, and the LoRA and layer-resolved evaluations were single-seed. Five further evaluations (GSE147424 epidermal control, Hu0220 leave-one-donor, GSE186433, GSE155683 and the CellPLM replication) followed the same protocols, with counts and partitions in Supplementary Methods.

### 4.6 Evaluation metrics and axis definition

#### Classification

The primary endpoint was the mean donor-specific macro-F1 over the four epithelial classes, with per-class precision, recall, F1 and support. Nonparametric 95% confidence intervals resampled donor identifiers (1,000 draws, seed 42) and averaged their precomputed scores; on the two-donor test this quantifies variation over the observed donors, not population uncertainty, and adapted-arm summaries average per-seed bounds, which are not joint intervals. Reference arms were single runs.

#### Differentiation-order correlation

The metric is the Spearman correlation between an embedding-derived projection and the specified stage rank, excluding NON_LAYER cells. For each checkpoint, centroids were computed from the evaluation cells grouped by reference stage label, the first right singular vector of the centered centroid matrix defined the axis, and its sign was oriented from the first to the last present stage. The result is an annotation-informed geometric readout, not label-free trajectory inference; marker expression did not enter the centroid calculation, although marker-derived annotation supplied the stage groups. Where specified for scGPT-human, embeddings were L2-normalized.

#### Other endpoints

LAA is the fraction of cells whose nearest neighbor in embedding space has an identical or adjacent stage; ECE is the frequency-weighted absolute difference between accuracy and confidence across ten probability bins (Figure S1). Layer-resolved measurement recomputed the metric at the embedding output (L0) and all 12 Geneformer hidden states for the 14,775 cells (Figure 3). Diffusion pseudotime and a rare-TAC-exclusion sensitivity used the external embeddings (Figures S9, S11). Program scores were fixed across models, with gene lists, interval and null settings in Supplementary Methods: stemness TP63, KRT15, KRT19, NFIB, CDH3; differentiation KRT12 and KRT3; cycling PCNA, MCM2, MKI67 and TOP2A.

Training initially used a marker-score reference axis; a seed-42 direction mismatch with the centroid-PCA definition (cosine 0.470) led to an approved protocol deviation of 2026-08-10 replacing it with a centroid-PCA axis fitted across epithelial training cells (changelog in Supplementary Methods). The training reference and the checkpoint-specific test axis shared a construction rule but were not the same fitted vector or input cells. A fixed-frozen-axis control fitted a direction once from the frozen model’s labeled test-donor centroids and reused it, which held projection selection fixed across checkpoints without removing the axis’s dependence on the annotated test population.

### 4.7 Provenance and contamination audit

Separation of the atlas from a test source was assessed independently of pretraining exposure; the download, checksum and manifest lock are in Supplementary Methods. A source-publication audit of the Geneformer-V2 corpus table assigned each dataset: GSE153515 matched a row and preceded assembly (same-corpus, not pretraining-naive), GSE299152 postdated assembly with no matching DOI (post-cutoff), and GSE147424 [39] and GSE202352 [40] matched skin rows (in-corpus cross-tissue). For scGPT-human, GSE153515 was absent from the census and GSE299152 postdated it, so both were designated out-of-corpus [6].

The source table recorded DOI, filtered cell count and organ but not donor or accession identity, and released shards contained rank-encoded expression, so individual test donors could not be matched directly. Exposure of the GSE153515 donors is therefore conservatively presumed, without claiming a leakage-free baseline; the paired post-cutoff test addresses a different exposure regime and does not retroactively remove exposure from the same-corpus result. A bounded cell-fingerprint check [41] sampled a fraction of the corpus and found no hits among the GSE153515 cells, with positive controls recovered in full and no negative-control false positives (parameters in Supplementary Methods); this validates the pipeline within the sampled material but does not exclude exposure, and the DOI audit remained the primary evidence.

### 4.8 Software and statistical analysis

Analysis used Python 3.12 with Scanpy, harmonypy, Hugging Face Transformers, PyTorch and scikit-learn [36]; custom modules and entry points are listed in Supplementary Methods. Statistical summaries distinguished donor resampling, cell resampling conditional on the observed donor and variation across training seeds. The primary Geneformer family comprised 26 tests with Benjamini–Hochberg FDR control at *q* = 0.05, testing positive association rather than differences between arms; arm contrasts used a paired donor-stratified cell bootstrap (2,000 replicates per seed, with the stage-centroid axis refit within each replicate, pooled across three seeds and reported as the 2.5th to 97.5th percentile). LAA was referred to a label-permutation null (2,000 permutations; null mean 0.642). A separate 21-test cross-model family had fixed membership, with six entries pending at freeze and the later CellPLM and combination runs outside it. Gate G1 required *ρ* ≥ 0.5 and label-shuffle *z* ≥ 3, and the historical severity convention labeled correlations near zero (*ρ <* 0.2) as catastrophic; reversed orderings were reported with their signed values rather than equated with noise.

## List of abbreviations

BH: Benjamini–Hochberg
CE: cross-entropy
ECE: expected calibration error
FDR: false discovery rate
GEO: Gene Expression Omnibus
HVG: highly variable gene
LAA: layer adjacency accuracy
LoRA: low-rank adaptation
LSC: limbal stem cell
OOD: out-of-distribution
PCA: principal component analysis
scFM: single-cell foundation model
TAC: transient-amplifying cell
UMAP: uniform manifold approximation and projection

## General

We thank the generators of the public datasets used in this study, in particular the Human Ocular Surface Atlas team (van Zyl et al.) and the authors of GSE153515, GSE299152, and GSE147424, for making single-cell data openly available.

## Author Contributions

**K.X.:** conceptualization, methodology, software, investigation, formal analysis, data curation, visualization, writing – original draft. **C.W.:** investigation, validation, writing – review & editing. **F.L.:** methodology, supervision, resources. **X.C.:** investigation, data curation. **X.W.:** investigation, data curation. **Y.Z.:** investigation, data curation. **T.P.:** investigation, validation. **J.T.:** investigation, visualization. **H.C.:** resources, supervision. **P.G.:** resources, supervision. **Q.D.:** supervision, project administration, writing – review & editing.

## Data Availability

All datasets analyzed in this study are publicly available; no new data were generated.

### Training data

CELLxGENE Discover collection 0f7d022a-46c7-4e64-be4c-e34adbb78089 (Single cell atlas of the human ocular surface; Human Ocular Surface Atlas), dataset 8ef06ea4-8d0f-4303-a652-7d4604402b1f, distributed as file 30127f02-d0b9-4b56-bf4c-e5b77e4989bd.h5ad (MD5 39f098367af95bc3e1ee92528ceb251e).

### External test data

GEO GSE153515 (17,587 cells from two donors, GSM4646295 and GSM4646296), GEO GSE299152 (21,374 epithelial cells from three donors after quality control), and GEO GSE147424 (cross-tissue control).

### Pretrained checkpoints

Geneformer-V2-104M (Hugging Face ctheodoris/Geneformer; snapshot 04c2b2e84da7c0f385c3f9ad8f3ec24bab6650e5); scGPT-human (perturblab/scgpt-human; scgpt 0.2.5, commit cebd6fae); CellPLM v1.0.0; scFoundation 01B resolution (Hugging Face mirror genbio-ai/scFoundation); UCE 33-layer (Figshare 10.608/m9.figshare.24320806).

### Code and results

Analysis code, evaluation scripts and aggregated result files are available at https://github.com/Xu-Kunk/Cornea-Ai and archived at https://doi.org/10.5281/zenodo.23911722. Aggregated result files are held in the results/ directory of the repository.

### Software availability

- Project name: Cornea-Ai
- Project home page: https://github.com/Xu-Kunk/Cornea-Ai
- Archived version: https://doi.org/10.5281/zenodo.23911722
- Operating system(s): Linux
- Programming language: Python
- Other requirements: none beyond the pinned environment recorded in the repository
- License: MIT

All experiments are reproducible with fixed random seeds (42, 123, 456), locked configuration files and SHA-256-locked fair-split manifests. Any additional information required to reanalyze the data reported in this paper is available from the corresponding author on reasonable request.

## Ethics approval and consent to participate

This study used only publicly available, de-identified datasets; no new human or animal subjects were recruited.

## Consent for publication

Not applicable.

## Declaration of generative AI and AI-assisted technologies

During the preparation of this work, the authors used DeepSeek-V4 series models (DeepSeek), served locally, for language polishing and code development. No scientific data, results, or images were generated by AI. After using these tools, the authors reviewed and edited all content and take full responsibility for the content of the publication.

## Supplementary Materials

**Supplementary Materials.** One PDF; 30 pages. Contains Figures S1–S12 with legends, Tables S1–S17, Data S1–S3, and Supplementary Methods SM1–SM12 (configuration, provenance and software details). The Supplementary Materials has no separate reference list; every work it cites is listed in the single reference list above.

